# Early Assessment Of The Pro-Arrhythmic Risk Of Pre-Clinical Drugs

**DOI:** 10.64898/2026.12.06.771753

**Authors:** Stewart Heitmann, Mohammed Atif, Satya Arjunan, Jamie I. Vandenberg, Adam P. Hill

**Affiliations:** Victor Chang Cardiac Research Institute, Darlinghurst, NSW 2010, Australia; School of Clinical Medicine, Faculty of Medicine and Health, UNSW Sydney, Australia; Victor Chang Cardiac Research Institute Innovation Centre, Darlinghurst, NSW 2010, Australia

**Keywords:** Safety pharmacology, Torsades de pointes, Pre-clinical screening, Lead optimization, Single test concentration, Axis of arrhythmia

## Abstract

Cardiac safety is a major concern for drug developers and regulators. Approximately one quarter of drugs withdrawn from the market between 1990 and 2006 were due to potentially lethal proarrhythmic side-effects. All of those drugs were found to interfere with the repolarization phase of the ventricular action potential by blocking the delayed rectifier potassium current (*I*_Kr_) which is carried by the human ether-à-go-go related gene (hERG) channel. As a result, international safety guidelines now require drugs to be screened for hERG block prior to conducting clinical trials. Yet the hERG test ignores the contributions of other ion currents that counterbalance *I*_Kr_. Multi-channel assays thus promise more accurate predictions of proarrhythmic risk, provided they can be applied in a practical manner. In the early stages of development, drug candidates are usually only tested at a single concentration. The present study presents a multi-channel assay which can be used to triage safety screening during the earliest stages of development. It uses the mathematical concept of the axis of arrhythmia to predict the pro-arrhythmic risk of a drug directly from its effect on the hERG and Cav1.2 channels at a single test concentration.

## 1 Introduction

Many classes of drugs bind to the human ether-à-go-go related gene (hERG) channel in ventricular cardiomyocytes, increasing the risk of lethal cardiac arrhythmias, such as torsades de pointes (Yap and Camm, 2003; Roden, 2004; Perrin et al., 2008). International safety guidelines (ICH, 2005, 2022) thus require new medicinal drugs to be assessed for hERG block prior to conducting trials in humans. Widespread pre-clinical testing led to the realisation that between 40% and 70% of new drug candidates are liable to block hERG (Witchel, 2007, 2011) although the majority of those drugs are unlikely to induce arrhythmia (Lester and Olbertz, 2016; Matos et al., 2026). This high incidence of false-positives motivated the formation of the Comprehensive *in vitro* Pro-arrhythmia Assay initiative (CiPA), which sought to develop a new cardiac safety paradigm that included multi-channel *in vitro* assays and computer models of cardiac electrophysiology (Sager et al., 2014; Colatsky et al., 2016; Fermini et al., 2016). Multiple ion-currents must be assessed because some channels counterbalance the hERG current, as is the case for the L-type calcium current (Markandeya and Kamp, 2015). Computational models serve to recapitulate the electrophysiology of the whole cell from the constituent ion-channels. The challenge has been to construct paradigms that are both acceptable to regulators and practical to apply in commercial drug-development pipelines.

Pharmaceutical companies strive to identify pro-arrhythmic liability as early as possible in the drug discovery process to reduce the costs of attrition (Fermini and Fossa, 2003; Danker and Möller, 2014). During the process of hit discovery, large-scale screening studies are used to identify candidate molecules that warrant further investigation (Hughes et al., 2011). Such broad screening is typically undertaken at a single test concentration. Safety assays, such as the hERG test, which rely on full dose-responses are too costly to be applied at this stage. They are instead deferred until lead development where secondary assays are used to screen the most promising candidates (Bell and Fermini, 2021). In the present study, we describe a method for screening drugs for pro-arrhythmic risk using a single test concentration. It uses the concept of the axis of arrhythmia (Heitmann et al., 2023, 2025) to predict the risk of arrhythmia using multiple ion-channels. The method can be applied during hit discovery, thereby reducing the cost of attrition during later phases of drug development.

## 2 Methods

The axis of arrhythmia (Heitmann et al., 2023, 2025) is a mathematical construct that describes the relationship between cardiac ion-channels and the propensity of the cardiomyocyte to elicit early after-depolarisations. It is used to predict the pro-arrhythmic risk of a drug from its simultaneous effect on multiple ion-channels. The principal ion-channels of interest are hERG and Cav1.2 (Figure 1A). The hERG channel carries the delayed rectifier potassium current (*I*_Kr_) which is is the main outward current for repolarising ventricular cardiomyocytes. The Cav1.2 channel carries the L-type calcium current (*I*_CaL_) which is the main inward current that sustains the plateau of the ventricular action potential. The conductance of *I*_Kr_ is denoted *G*_Kr_, and that of *I*_CaL_ is denoted *G*_CaL_. Drugs which bind to hERG and Cav1.2 will interfere with the delicate balance between *I*_Kr_ and *I*_CaL_, potentially inducing early after-depolarizations in the cardiomyocyte, which in turn, can trigger ventricular arrhythmia (**?**Weiss et al., 2010).

**Figure 1:**
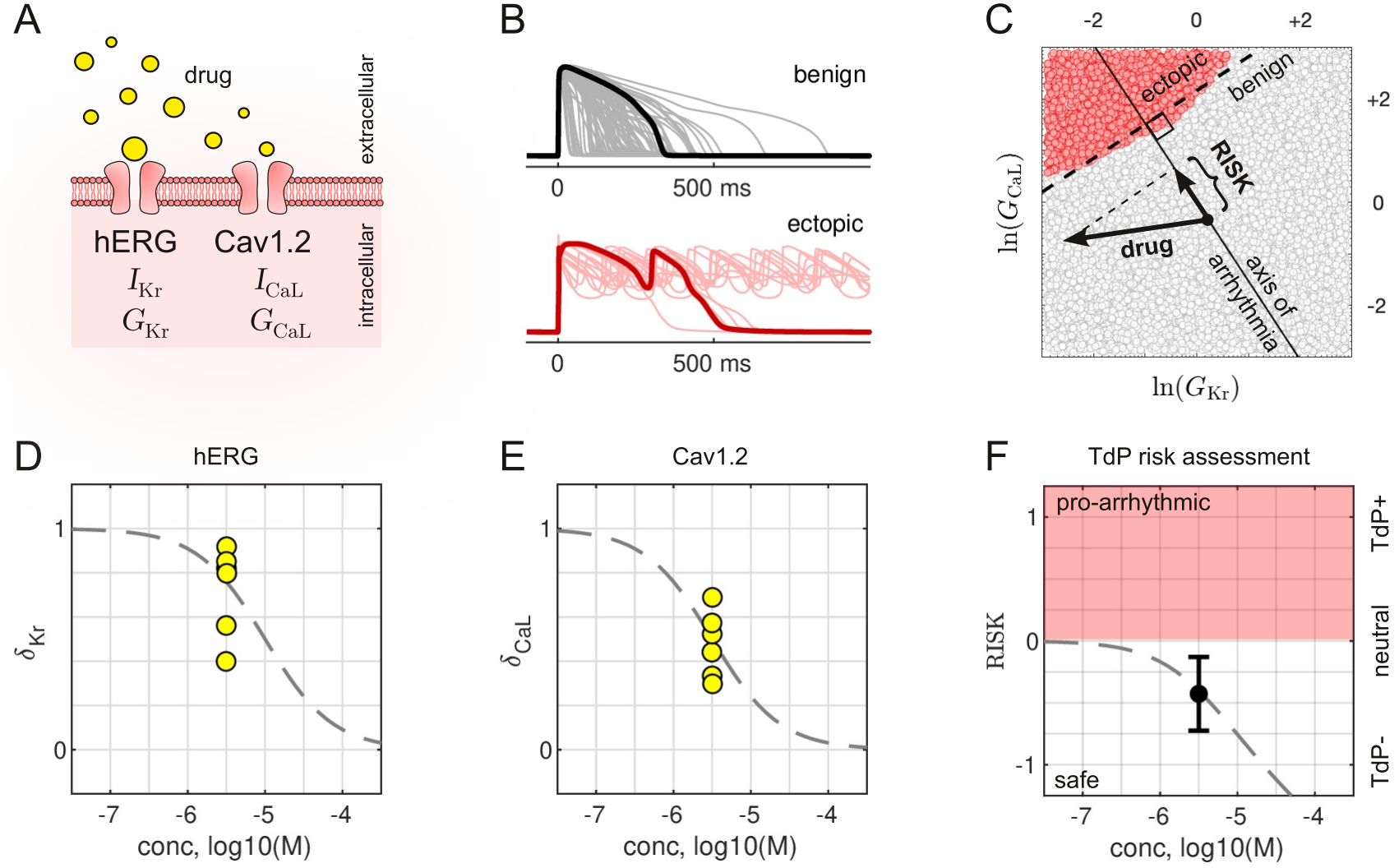
Assessing the proarrrhythmic risk of a drug with the axis of arrhythmia. (A) Drugs alter the conduction of ions through channels in the cell membrane. The two main cardiac ion-channels implicated in ventricular arrhythmias are hERG and Cav1.2. The hERG current is denoted *I*_Kr_ and its conductance is denoted *G*_Kr_. Similarly, the Cav1.2 current is *I*_CaL_ and its conductance is *G*_CaL_. (B) Action potentials from simulated cardiomyocytes with randomised *G*_*Kr*_ and *G*_*CaL*_. Cardiomyocytes that exhibit early after-depolarizations (ectopic) are deemed to be proarrhythmic. (C) Parameter map showing the relationship between *G*_*Kr*_, *G*_*CaL*_ and ectopy. Each point in the map represents one cardiomyocyte, with ectopic cells in red and benign cells in gray. Drugs shift the position of cardiomyocytes, as illustrated by the arrow. The axis of arrhythmia is perpendicular to the boundary (heavy dashed line) that separates the benign and ectopic regimes. It serves as a yardstick for measuring the proarrhythmic risk of the drug. (D) The fractional conductance of hERG in response to a fictitious drug, where *δ*=0 corresponds to 100% block and *δ*=1 corresponds to 0% block. The yellow circles represent experimental observations at a single test concentration (10^*−*5.5^ M). The dashed curve represents the true dose-response, which is unknown to the experimenter. (E) The fractional conductance of Cav1.2 in response to the same drug. (F) The proarrhythmic risk profile of the drug, where scores in the shaded region are unsafe. The dashed curve is the theoretical risk profile constructed from the true dose-responses using the axis of arrhythmia. The error bar is the empirical estimate of risk obtained from the experimental observations at the single test concentration. TdP = torsades de pointes. TdP+ indicates pro-arrhythmia. TdP- indicates anti-arrhythmia. Panels A–C are redrawn from Heitmann et al. (2023).

In computer simulations of the cardiac action potential (Figure 1B), drugs are mimicked by manipulating the conductance parameters of the ion currents. In this case, *G*_Kr_ and *G*_CaL_ were manipulated at random in order to survey all possible combinations of ion channel effects (Heitmann et al., 2023). The electrophysiology was analysed by labelling those cardiomyocytes that exhibited early after-depolarisations as ectopic (red) and those that did not as benign (black). Ectopic myocytes were found to occupy a distinct region of the parameter space (Figure 1C, red). Furthermore, the boundary between the two regions (red versus white) could be approximated by a linear boundary (Heitmann et al., 2023).

The axis of arrhythmia is the line that runs perpendicular to the linear boundary (Figure 1C). On average, it indicates the shortest pathway to arrhythmia (ectopy) for every cardiomyocyte in the benign region. As such, the axis serves as a yardstick for measuring the pro-arrhythmic effect of a drug. This is achieved by projecting the effect of the drug on the conductivity of the ion-channels (Figure 1C, arrow) onto the axis of arrhythmia. The length of that projection is the metric of proarrhythmic risk (Heitmann et al., 2023). It describes how far the drug shifts the cardiomyocyte toward (or away from) the proarrhythmic regime. By convention, drugs that shift the cardiomyocyte *toward* the proarrhythmic regime have a *positive* score (RISK*>*0), and those that shift it *away* have a *negative* score (RISK*<*0). The score has no units.

### 2.1 Dose-Response

To date, the axis of arrhythmia has only been applied to drugs that have full dose-response profiles for each channel (Heitmann et al., 2023, 2025). Those profiles were reconstructed from publicy available drug datasets (Llopis-Lorente et al., 2020) using the Hill equation,

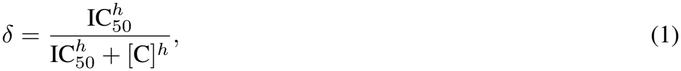

where *δ* ∈ [0, 1] is the fractional conductance of the ion-channel, [C] is the plasma concentration of the drug, IC_50_ is the half-maximal inhibitory concentration, and *h* is the slope parameter. The conductance of the drug-bound channel is hence expressed as a fraction of the channel’s baseline conductance,

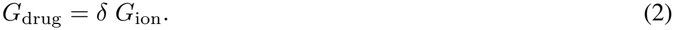

The drug-induced change in conductance can be analysed separately from the individual cardiomyocytes by applying the logarithmic transform to Equation (2),

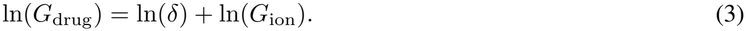

For convenience, we define the action of the drug as *α* = ln(*δ*). For two ion-channels, it is expressed as the vector,

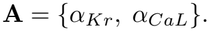

For a given [C], it corresponds to the arrow in Figure 1C.

### 2.2 Risk Metric

The proarrhythmic risk of the drug is measured by projecting vector **A** onto the axis of arrhythmia. The basis vector of the axis is defined as,

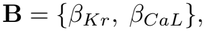

where *β*_Kr_=*−*0.582 and *β*_CaL_=0.813 are the coefficients of the axis in two ion-channels (Heitmann et al., 2025, Table 4). Our metric of risk,

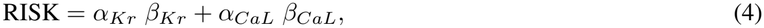

is simply the dot product of **A** and **B** (Heitmann et al., 2023). By convention, **B** points toward the ectopic regime. Consequently, proarrhythmic drugs have positive scores, and anti-arrhythmic drugs have negative scores.

### 2.3 Single Concentration Tests

Figures 1D and 1E show the theoretical dose response profiles (dashed lines) of hERG and Cav1.2 to a fictitious drug. In our previous studies (Heitmann et al., 2023, 2025) such profiles were used to construct the drug’s theoretical proarrhythmic risk profile across all plasma concentrations, as shown by the dashed line in Figure 1F. However, that approach requires extensive patch clamping studies to estimate the IC_50_ and *h* parameters for each ion-channel, which is simply not feasible in the early stages of drug development where many candidate drugs must be screened quickly. Here, we present a method for estimating the proarrhythmic risk of a drug (error bar in Figure 1F) directly from the experimental observations of hERG and Cav1.2 at a single test concentration (yellow circles in Figures 1D and 1E) without using Hill curves.

## 2.4 Expected Risk

The risk metric (Equation 4) cannot be applied directly to patch-clamp data because there is no way of pairing the *α*_Kr_ and *α*_CaL_ observations between ion-channel experiments. Nevertheless, analysis can proceed by treating the metric as a linear combination of random variables in *α*_Kr_ and *α*_CaL_. The *expected* risk score at a single test concentration,

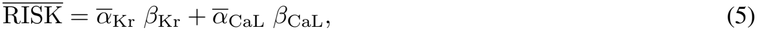

can thus be calculated from the average observations in each channel, denoted here as 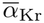 and 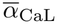. Likewise, the standard error (SE) of the risk score,

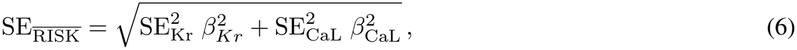

can be calculated from the standard errors within the channels, where 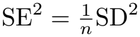 and 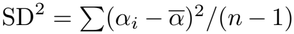 is the standard deviation of the observations.

The degrees of freedom (df) of the expected risk is given by the Welch-Satterthwaite equation,

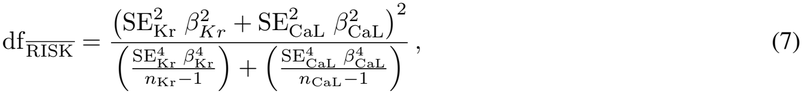

under the conservative assumption that SE_Kr_ ≠ SE_CaL_ and *n*_Kr_ ≠ *n*_CaL_.

### 2.5 hERG Safety Margin

The hERG safety margin is the acceptable margin between the therapeutic plasma concentration of the drug and its IC_50_ for hERG. The size of the margin is subject to ongoing refinement. Redfern et al. (2003) originally proposed a 30-fold safety margin from the analysis of 100 drugs. Gintant (2011) later found that a 45-fold safety margin was more consistent with thorough QT studies. Leishman et al. (2020) increased that estimate to 50-fold. The training materials that accompany the latest ICH E14/S7B (2022) guidelines gives an example that uses a 51-fold safety margin. In that example, the margin was derived from three reference drugs (moxifloxacin, ondansetron, dofetilide) that served as positive controls (ICH, 2022, Supplementary Table 1-C). For our purposes, we adopted the 50-fold safety margin for hERG as the baseline for defining the safety threshold for our multi-channel risk metric.

**Table 1:** One-sided hypothesis tests.

|  | Right-sided test for pro-arrhythmia | Left-sided test for safety |
|---|---|---|
|  | H<sub>0</sub>: $\overline{\mathrm{RISK}}$≤0.012 | H<sub>0</sub>: $\overline{\mathrm{RISK}}$≥0.012 |
|  | H<sub>1</sub>: $\overline{\mathrm{RISK}}$>0.012 | H<sub>1</sub>: $\overline{\mathrm{RISK}}$<0.012 |
| Accept H<sub>0</sub> | No evidence for pro-arrhythmic risk | No evidence for safety |
| Reject H<sub>0</sub> | Conclude the drug is pro-arrhythmic | Conclude the drug is safe |

## 2.6 Multi-Channel Safety Threshold

The safety threshold in the present study is the critical RISK score at which the drug is considered to be unsafe. We defined the safety threshold to be equivalent to the 50-fold safety margin for a pure hERG blocker. It was calculated by substituting 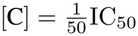 into the Hill equation for hERG,

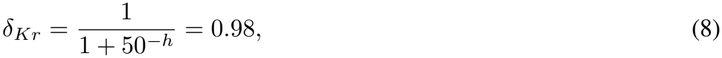

under the assumption that *h* = 1. The Cav1.2 channel is unaffected by a pure hERG blocker, so *δ*_CaL_ = 1. The risk score of a pure hERG blocker at the 50-fold safety margin is thus a constant,

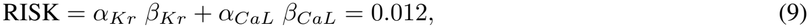

where *α*_Kr_ = ln(0.98), *α*_CaL_ = ln(1), *β*_Kr_ = *−*0.582 and *β*_CaL_ = 0.813. Risk scores which exceeded this threshold (RISK *>* 0.012) were deemed to be pro-arrhythmic.

### 2.7 Hypothesis tests

Formal hypothesis tests were used to classify a given concentration of drug as either pro-arrhythmic or safe. This was achieved by comparing the observed risk scores to the safety threshold using one-sided t-tests (Table 1). The right-sided test assessed the likelihood of the observations given the null hypothesis that the drug is indeed safe. Conversely, the left-sided test assessed the likelihood of the observations given the null hypothesis that the drug is indeed pro-arrhythmic. The null hypotheses were rejected if the observations were deemed to be too unlikely. Each one-sided test each used a critical value of *p<*0.025 so that it tail matched those of a two-sided 95% confidence interval. If neither of the null hypotheses were rejected then the results were deemed to be inconclusive.

### 2.8 Patch-Clamp electrophysiology for hERG

Chinese Hamster Overy (CHO) cells expressing hERG (CHO hERG-Duo cell line, B’SYS GmbH, Witterswil, Switzerland) were cultured in Hams F12 nutrient mix containing 10% FBS. To maintain expression, CHO-hERG Duo culture media was supplemented with 100 *µ*g.mL^*−*1^ Hygromycin (ThermoFisher, cat #: 10687010) and 100 *µ*g.mL^*−*1^ Geneticin (ThermoFisher, cat #: 10131027). Cells were incubated at 37 °C with 5% CO2. TrypLETM Express Enzyme (ThermoFisher Scientific) was used to passage cells every 2–3 days, with experiments performed within 48–72 hours post passage.

Electrophysiological recordings were performed using the SyncroPatch 384PE (Nanion Technologies, Munich, Germany) automated patch-clamp system. NPC-384 one-hole S-type plates were used in all recordings. CHO-hERG Duo cells were dissociated prior to experiments with TrypLETM and resuspended to a density of 5 x 10^5^ cells/mL. All cells were resuspended in External [-]Ca^2+^ [-]Mg^2+^ solution (Nanion Technologies, cat no.: 08 3011), containing (in mM): 140 NaCl, 4 KCl, 5 Glucose, 10 HEPES, pH 7.4 with NaOH (289 mOsm). To optimize cell and recording viability, cells were incubated at 4 °C for 5–15 minutes after cell detachment and before resuspension, and again for at least 1 hour prior to the start of experiments.

For whole cell recordings, Internal solution contained (in mM): 10 NaCl, 10 KCl, 110 KF, 10 HEPES, 10 EGTA, pH 7.2 with KOH (285 mOsm) (Nanion Technologies, cat no.: 08 3007). For seal enhancing, External NMDG 60 Ca 10 was used (Nanion Technologies, cat no.: 083011), containing (in mM): 80 NaCl, 60 NMDG, 4 KCl, 10 CaCl_2_, 1 MgCl_2_, 5 glucose, 10 HEPES, pH 7.4 with HCl (313 mOsm), and for extracellular solution, External NMDG 60 solution (Nanion Technologies, cat no.: 08 3004) was used, containing (in mM): 80 NaCl, 60 NMDG, 4 KCl, 2 CaCl_2_, 1 MgCl_2_, 5 glucose, 10 HEPES, pH 7.4 with HCl (289 mOsm). All experiments were performed at ambient temperatures of 24.9 *±* 0.75 °C unless otherwise specified.

To elicit hERG currents, cells were voltage clamped at a -80 mV holding potential, then stepped for 100 ms to a voltage of -100 mV and then back again to -80 mV for 100ms. They were then further depolarized for 3000 ms to a potential of 40 mV, before stepping down to -40mV for 500 ms, with a 10 s start-to-start interval. The degree of drug block was assessed as change in the peak amplitude of the hERG current measured during the 500 ms/-40 mV voltage step after drug addition and once current had reached a steady state of block.

### 2.9 Patch-Clamp electrophysiology for Cav1.2

Chinese Hamster Overy (CHO) cells inducibly expressing Cav1.2 (hCav1.2-CHO inducible cell line, NMI TT Pharmaservices, cat #: Cav1.2 IGAMI_DOX-off, Reutlingen, Germany) were cultured in Hams F12 nutrient mix containing 10% FBS. To maintain expression, CHO-Cav1.2 culture media was supplemented with 600 *µ*g.mL^*−*1^ Hygromycin B (ThermoFisher, cat #: 10687010) and 600 *µ*g.mL^*−*1^ Gentomycin. Doxycycline hyclate (Sigma-Aldrich, D9891) was included into CHO-Cav1.2 culture medium at a concentration of 400 ng.mL^*−*1^, and removed 12–24 hours prior to experiments. Cells were incubated at 37°C with 5% CO2. TrypLETM Express Enzyme (ThermoFisher Scientific) was used to passage cells every 2–3 days, with experiments performed within 48–72 hours post passage.

Electrophysiological recordings were performed using the SyncroPatch 384PE (Nanion Technologies, Munich, Germany) automated patch-clamp system. NPC-384 four-hole S-type plates were used in all recordings. CaV-CHO cells were dissociated prior to experiments with TrypLETM and resuspended to a density of ∼5 x 10^5^ cells/mL. All cells were resuspended in External [-]Ca^2+^ [-]Mg^2+^solution (Nanion Technologies, cat no.: 08 3011), containing (in mM): 140 NaCl, 4 KCl, 5 Glucose 10 HEPES, pH 7.4 with NaOH (289 mOsm). To optimize cell and recording viability, cells were incubated at 4°C for 5–15 minutes after cell detachment and before resuspension, and again for at least 1 hour prior to the start of experiments.

For whole cell recordings internal solution contained (in mM): 10 NaCl, 10 CsCl, 110 CsF, 10 HEPES, 10 EGTA, pH 7.2 with CsOH (285 mOsm)(Nanion technologies, cat no.: 08 3008), containing. For seal enhancing, External NMDG 60 Ca 10 was used (Nanion technologies, cat no.: 083011), containing (in mM): 80 NaCl, 60 NMDG, 4 KCl, 10 CaCl_2_, 1 MgCl_2_, 5 glucose, 10 HEPES, pH 7.4 with HCl (313 mOsm), and for extracellular solution, External NMDG 60 solution (Nanion technologies, cat no.: 08 3004) was used, containing (in mM): 80 NaCl, 60 NMDG, 4 KCl, 2 CaCl_2_, 1 MgCl_2_, 5 glucose, 10 HEPES, pH 7.4 with HCl (289 mOsm). All experiments were performed at ambient temperatures of 24.9 *±* 0.75 °C unless otherwise specified.

Cells were voltage clamped at a -80 mV holding potential, then stepped for 40 ms to a voltage of 0 mV to elicit peak CaV currents, then being further depolarized for 200 ms to a potential of 30 mV, before ramping back down to -80 mV over a period of 99 ms , with a 15 s start-to-start interval. The degree of drug block was assessed as change in the peak current amplitude of the inward CaV current measured during the 0 mV voltage step after drug addition and once current had reached a steady state of block. The responses were converted to percentage block after normalising against the negative control to account for current run-down.

## 3 Results

We began by testing the method on two simulated drugs with known dose-response profiles. Specifically, a theoretical hERG blocker (IC_50_=10^*−*6^ M) that does not block Cav1.2, followed by a theoretical anti-arrhythmic that blocks both hERG (IC_50_=10^*−*6^ M) and Cav1.2 (IC_50_=10^*−*7^ M). We then tested the method on three real drugs (bepridil, verapamil, diltiazem) that each block hERG and Cav1.2 and have known clinical risk labels. According to Credible Meds (crediblemeds.org), bepridil is known to be torsadogenic (class 1) whereas verapamil and diltiazem both exhibit no risk (class 4). Lastly, we recapitulated data from each of those drugs to demonstrate an omnibus drug screening procedure using only a single test concentration (10^*−*5^ M).

### 3.1 Case of a theoretical hERG blocker

The method was applied to a simulated drug that only blocks the hERG channel (Figure 2). Here, we demonstrate the method across multiple test concentrations for the sake of completeness. The theoretical hERG response (dashed gray line in Figure 2A) was defined by the Hill equation with IC_50_=10^*−*6^ M and *h*=1. The simulated observations (yellow circles) were constructed by sampling the theoretical response while imposing Gaussian noise (*µ*=0, *σ*=0.5) on the IC_50_ parameter. For realism, the number of samples at each test concentration were varied between *n*=4 and *n*=6. By definition, the Cav1.2 channel did not respond (Figure 2B).

**Figure 2:**
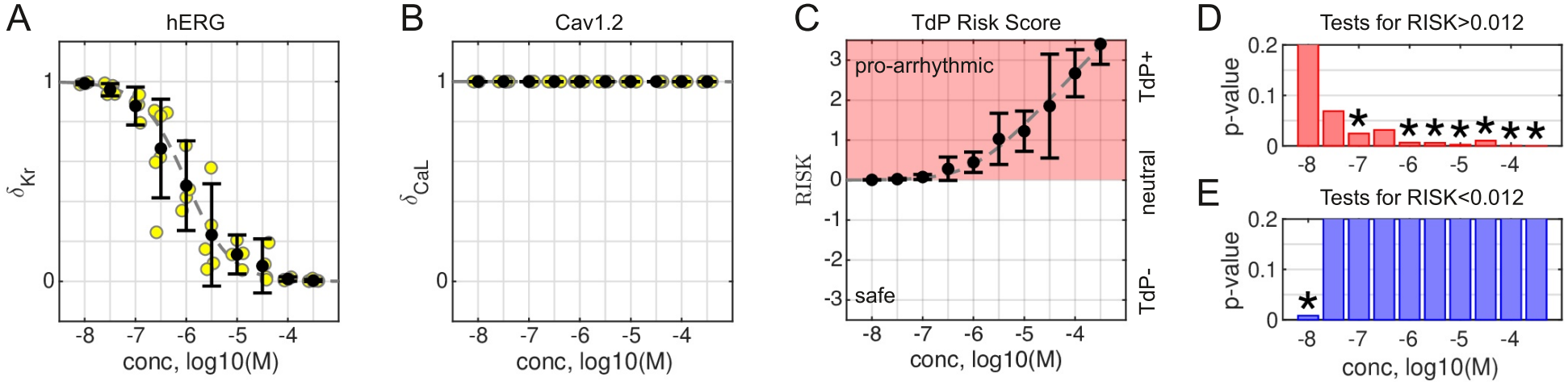
Case of a theoretical hERG blocker. (A) Dose-response of hERG where IC_50_=10^*−*6^ M. The dashed gray line is the Hill curve (Equation 1). The yellow circles are simulated observations. The black circles are the means of the observations at each test concentration. The error bars are the 95% confidence intervals of the standard error of the mean. (B) Dose-response of the Cav1.2 channel which is unaffected by the drug. (C) The pro-arrhythmic risk profile returned by our method. The dashed gray line is the theoretical risk curve. The black circles are the observed RISK scores. The error bars are the 95% confidence interval of the standard error of the mean. The safety threshold (RISK=0.012) corresponds to the 50-fold safety margin of a pure hERG blocker. Scores in the pink region (RISK*>*0.012) indicate pro-arrhythmia. Scores in the white region (RISK*<*0.012) indicate safety. (D) Right-tailed hypothesis tests for pro-arrhythmia. (E) Left-tailed hypothesis tests for safety. Asterisks indicate significant test results (*p<*0.025).

The expected risk scores (Figure 2C) were calculated from the averaged observations of hERG conductivity and Cav1.2 conductivity at their respective test concentrations. The drug was deemed to be pro-arrhythmic at concentrations where the risk scores significantly exceeded the safety threshold 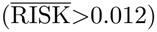 according to a right-sided t-test. Likewise, the drug was deemed to be safe at concentrations where the risk score was significantly *below* the safety threshold 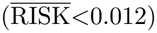 according to a left-sided t-test. Risk scores that satisfied neither of those t-tests were deemed to be inconclusive (Table 1).

Figure 2D shows the p-values for the right-sided t-tests. Asterisks indicate statistically significant outcomes (*p<*0.025). The smallest plasma concentration where the risk score significantly exceeded the safety threshold was 10^*−*7^ M. The putative therapeutic plasma concentration should be kept be under this limit, as a minimal safety requirement.

Figure 2E shows the corresponding left-sided t-tests. The highest safe plasma concentration was found to be 10^*−*8^ M. It marks the upper limit of the therapeutic concentration for a conservative safety strategy. It is no coincidence that the largest safe dose (10^*−*8^ M) and the smallest pro-arrhythmic dose (10^*−*7^ M) both straddle the 50-fold safety margin of our pure hERG blocker (10^*−*7.7^ M) since that is how the safety threshold was defined.

This case illustrates the relationship between our safety threshold and the 50-fold safety margin for a pure hERG blocker. With respect to early-stage safety screening, 8 out of the 10 tests returned conclusive findings, which suggests that single-concentration tests are practical for triaging pro-arrhythmic risk.

### 3.2 Case of a theoretical anti-arrhythmic drug

We next applied the method to a simulated drug (Figure 3) which blocks Cav1.2 (IC_50_=10^*−*7^ M) at a lower concentration than it blocks hERG (IC_50_=10^*−*6^ M). Such drugs are anti-arrhythmic in the sense that blocking Cav1.2 suppresses early after-depolarizations that would otherwise be promoted by hERG block (McMillan et al., 2017; Ballouz et al., 2021; Heitmann et al., 2023). In this case, the hERG data is identical to that of the previous simulation.

**Figure 3:**
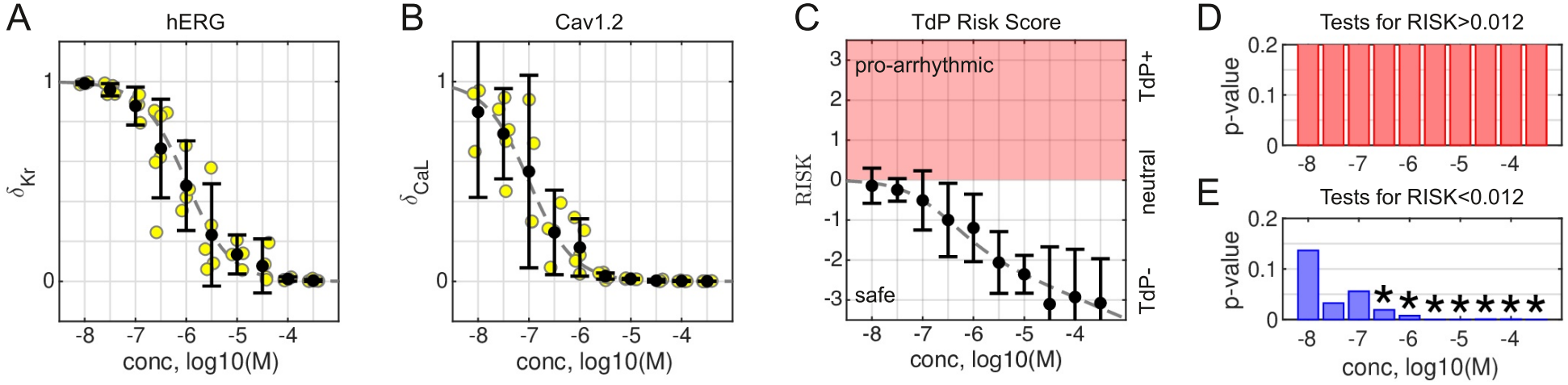
Case of a theoretical anti-arrhythmic drug. (A) Dose-response of hERG where IC_50_=10^*−*6^ M. (B) Dose-response of Cav1.2 where IC_50_=10^*−*7^ M. (C) The pro-arrhythmic risk profile. (D) Right-sided t-tests for pro-arrhythmia. (E) Left-sided t-tests for safety. Asterisks indicate significant test results (*p<*0.025).

The ensuing risk scores (Figure 3C) fell below the safety threshold, as expected for an anti-arrhythmic drug. The right-sided t-tests found no evidence of pro-arrhythmic risk at any test concentration (Figure 3D), and the left-sided t-tests found that plasma concentrations of 10^*−*6.5^ M and above were indeed safe (Figure 3E). Test concentrations below 10^*−*6.5^ M were inconclusive.

Overall, the proposed method found the drug had no indications of pro-arrhythmic liability. In comparison, the conventional hERG test would have erroneously classified this drug as pro-arrhythmic (false-positive) for plasma concentrations of 10^*−*7.7^ M and higher. That being the 50-fold safety margin of hERG block for this drug. This case illustrates the superiority of the multi-channel approach used by the proposed method compared to a single-channel hERG assay.

### 3.3 Case of bepridil

Bepridil is a potassium and calcium channel blocker (Gill et al., 1992) that was withdrawn from the US market due to its risk of inducing torsades de pointes (Woosley et al., 2019). We used it to demonstrate our method on a real drug with known pro-arrhythmic risk. The dose-responses of hERG (Figure 4A) and Cav1.2 (Figure 4B) were measured across a range of test concentrations using high-throughput patch-clamping techniques.

**Figure 4:**
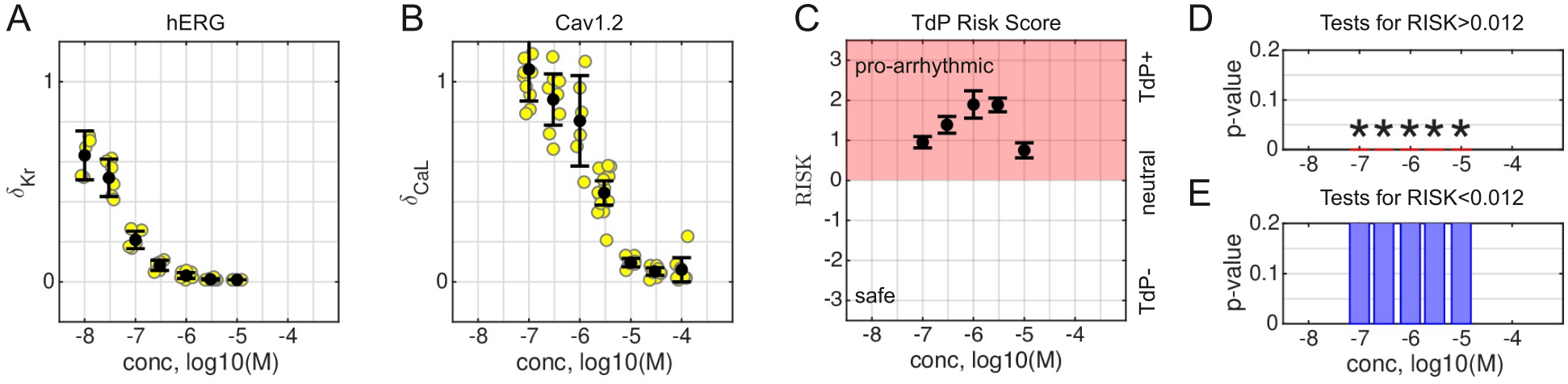
Case of bepridil which carries a known risk of inducing torsades de pointes. (A) Dose-response of hERG. (B) Dose-response of Cav1.2. (C) The risk profile calculated at concentrations that are common to both channels. (D) Right-sided t-tests for pro-arrhythmia. (E) Left-sided t-tests for safety. Asterisks indicate significant test results (*p<*0.025).

Hill curves were not fitted to the response data. Instead, the 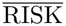 scores were calculated at each test concentration where data was available in both channels (10^*−*7^ M, 10^*−*6.5^ M, … , 10^*−*5^ M). The resulting scores clearly exceeded the safety threshold for pro-arrhythmic risk (Figure 4C). The right-sided t-tests confirmed that bepridil was significantly pro-arrhythmic at those test concentrations (Figure 4D, asterisks). Likewise, the left-sided t-tests found that none of those concentrations were safe (Figure 4E). Taken together, these findings are consistent with the clinical label for bepridil as a pro-arrhythmic drug.

This case demonstrates how the pro-arrhythmic risk of a real drug can be estimated without fitting Hill curves. It also illustrates a practical limitation of the risk metric (Equation 5) wherein the *α* = ln(*δ*) terms blow out to infinity in cases of 100% block (*δ* = 0). In our patch-clamp experiments, bepridil routinely blocked the hERG channel by 100% at plasma concentrations of 10^*−*5^ M and above. The solution was to cap all observations at 99% block (*δ* = 0.01).

### 3.4 Case of verapamil

Verapamil is an approved anti-arrhythmic that simultaneously blocks hERG and Cav1.2 with no clinical evidence of inducing torsades de pointes (Singh et al., 1978; Woosley et al., 2019). We used it to validate our method on a drug that is known to be safe despite blocking hERG. As before, the responses of hERG (Figure 5A) and Cav1.2 (Figure 5B) were obtained using high-throughput patch-clamp techniques, with individual observations capped at 99% block.

**Figure 5:**
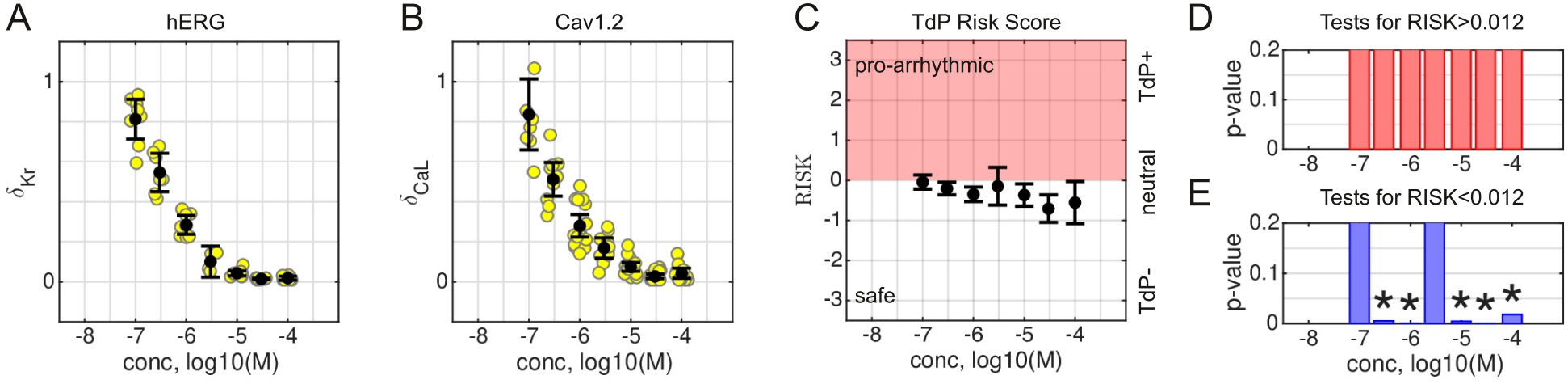
Case of verapamil which has no clinical evidence of inducing torsades de pointes. (A) Dose-response of hERG. (B) Dose-response of Cav1.2. (C) The pro-arrhythmic risk profile. (D) Right-sided t-tests for pro-arrhythmia. (E) Left-sided t-tests for safety. Asterisks indicate significant test results (*p<*0.025).

The risk scores for verapamil either straddled the safety threshold, or fell below it (Figure 5C). The right-sided t-tests found no evidence for pro-arrhythmic risk at any test concentration (Figure 5D). The left-sided t-tests found evidence that verapamil was safe at plasma concentrations of 10^*−*6.5^ M, 10^*−*6^ M, 10^*−*5^ M, 10^*−*4.5^ M and 10^*−*5^ M (Figure 5E, asterisks). The findings at 10^*−*7^ M and 10^*−*5.5^ M were inconclusive.

This case illustrates that the safety of verapamil was correctly predicted in five out of seven cases, with the highest safe plasma concentration being 10^*−*4^ M. Nevertheless, the borderline case at 10^*−*5.5^ M suggests that verapamil may be on the cusp of pro-arrhythmic liability at these doses.

### 3.5 Case of diltiazem

Diltiazem is another drug that blocks hERG and Cav1.2 with no clinical evidence of torsades de pointes (Woosley et al., 2019). The dose-responses of hERG and Cav1.2 are shown in Figures 6A and 6B, respectively. The ensuing risk profile is shown in Figure 6C. As always, 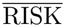 scores are only defined for those concentrations where data is present in both channels. Those scores strongly suggest that diltiazem is safe. This is confirmed by the right-sided t-tests which found no evidence of pro-arrhythmia at any test concentration (Figure 6D). Likewise, the left-sided t-tests found significant evidence that diltazem is safe at all test concentrations (Figure 6E). These conclusions agree with the clinical evidence that diltiazem has no pro-arrhythmic liability.

**Figure 6:**
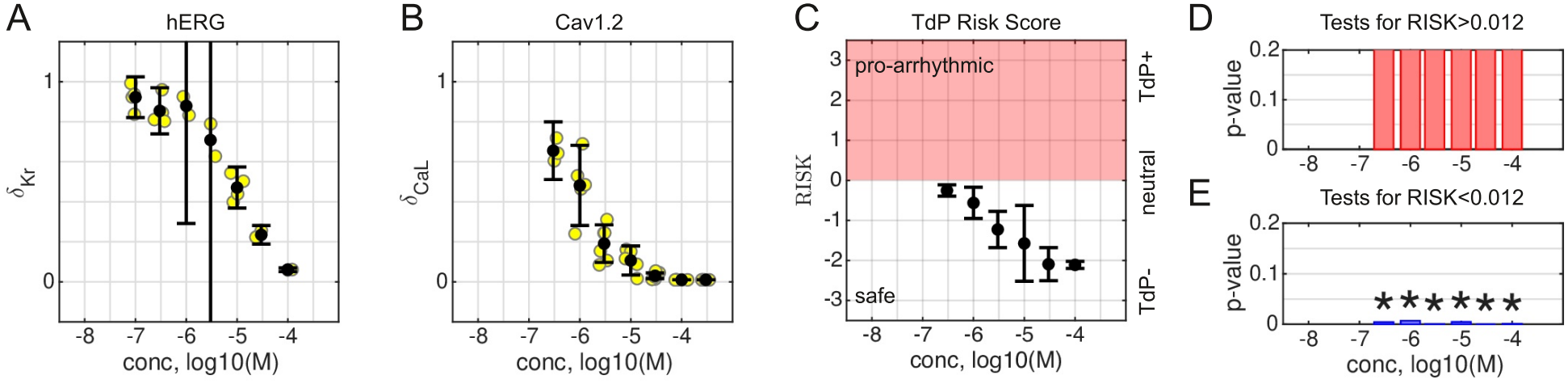
Case of diltiazem, which carries no risk of TdP. (A) Dose-response of hERG. The large confidence intervals for 10^*−*6^ M and 10^*−*5.5^ M are due to very small sample sizes (*n*=2) at those concentrations. (B) Dose-response of Cav1.2. (C) The pro-arrhythmic risk profile. (D) Right-sided t-tests for pro-arrhythmia. (E) Left-sided t-tests for safety. Asterisks indicate significant test results (*p<*0.025).

### 3.6 Omnibus drug screening

For the sake of illustration, we re-analysed the data for bepridil, verapamil and diltiazem at a single plasma concentration (10^*−*5^ M) as though we were conducting a safety screen for three new compounds. The responses of hERG (Figure 7A), Cav1.2 (Figure 7B) and the corresponding 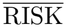 scores for each drug (Figure 7C) are recapitulated from Figures 4–6. At this test concentration, bepridil significantly exceeded the safety threshold for pro-arrhythmic risk (M=0.75, SE=0.08, *t*(7.0)=9.27, *p<*0.001). We would therefore expect bepridil to be abandoned at this point. On the other hand, diltiazem scored significantly *below* the safety threshold (M=*−*1.57, SE=0.34, *t*(4.1)=*−*4.60, *p*=0.009). Hence we would expect diltiazem to progress to the next stage of development. Verapamil too scored significantly below the safety threshold (M=*−*0.04, SE=0.05, *t*(5.9)=*−*1.12, *p*=0.005), although it was much closer to the safety threshold than diltiazem. We would therefore expect verapamil to be treated with caution since it might still be pro-arrhythmic at nearby doses.

**Figure 7:**
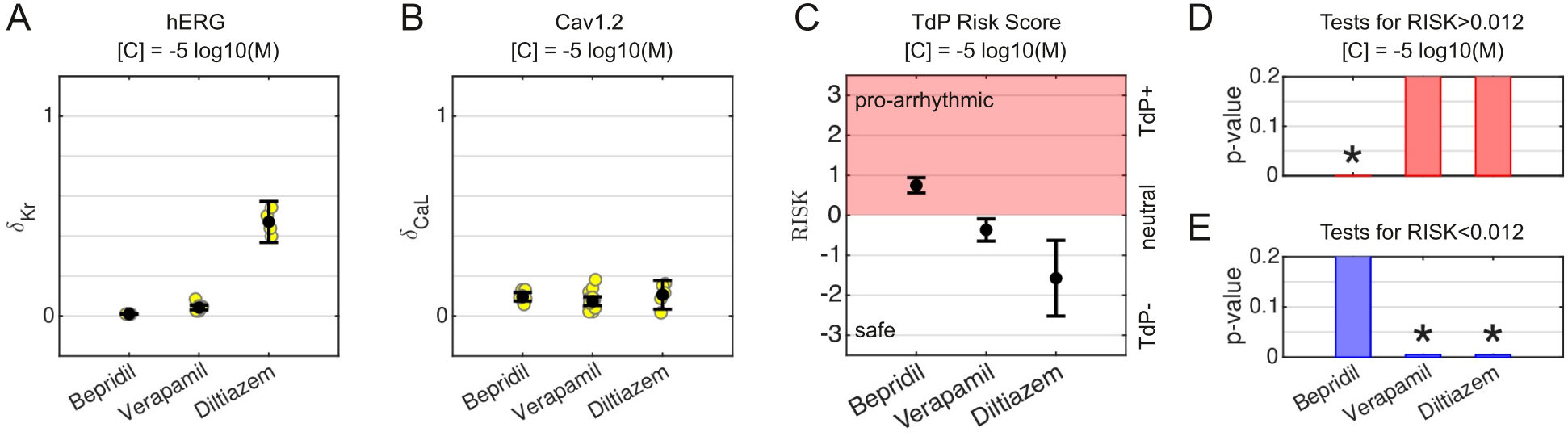
Omnibus drug screening using a single test concentration of 10^*−*5^ M. (A) The responses of hERG to bepridil, verapamil and diltiazem. (B) The corresponding responses of Cav1.2. (C) The pro-arrhythmic risk scores for each drug. (D) Right-sided t-tests for pro-arrhythmia. (E) Left-sided t-tests for safety. Asterisks indicate significant test results (*p<*0.025). All data is recapitulated from Figures 4–6.

## 4 Discussion

The present study describes a new method for predicting the pro-arrhythmic risk of a drug directly from its effect on hERG and Cav1.2 at a single test concentration. We offer it as a practical method for assessing the pro-arrhythmic liability of new chemical compounds early in development, particularly where large numbers of compounds are screened at a single dose.

The metric is derived from the axis of arrhythmia (Heitmann et al., 2023) where the two-channel test is more accurate (90.8% versus 86.0%) than the single-channel hERG test alone (Heitmann et al., 2025). Previously, the axis of arrhythmia had only be applied to Hill curves that were fitted to a full dose-response. Our advance is to reformulate the risk metric as a linear combination of random variables that represent the observed ion-channel responses at a given plasma concentration. The reformulated metric allows drugs to be triaged for safety with a single test concentration prior to recruiting more costly full dose-response studies. The method also returns the uncertainty (standard error) of the prediction, thus satisfying the ICH E14/S7B guidelines for quantifying measurement error (ICH, 2022).

Ultimately, the pro-arrhythmic risk of a drug must be interpreted in the context of its therapeutic dose, which is rarely known in advance. Our method does not use the therapeutic plasma concentration as input. Rather, the result of the test informs the upper or lower bounds of a putative therapeutic concentration which itself is subject to refinement as development progresses. Previous risk scores remain valid when the assay is repeated at a new test concentration. The evidence simply accumulates with each new test. Indeed, a full risk profile could be iteratively assembled from multiple single-dose studies using this method.

### 4.1 Limitations

#### Cases of 100% block

The 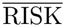 metric blows out to infinity when either ion channel is blocked by 100%. We avoided this problem by capping observations at 99% block. However, those truncated responses are not a true representation of the drug’s effect and should be interpreted with care, particularly when both channels are fully blocked.

#### Small sample sizes

It is known that the Welch-Satterthwaite approximation of the degrees of freedom (Equation 7) can produce unreliable estimates for *n <* 7 (Ballico, 2000; OHagan et al., 2022) which can result in unreliable confidence intervals for our estimates of 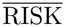. Some of our observations had sample sizes as small as *n* = 2. For best results, each ion channel should have at least *n* = 7 observations for each test concentration.

## 4.2 Acknowledgements

This study was supported by Australian NHMRC grants app1182032 and app1182623 and NSW Health cardiovascular capacity building grant.

## 4.3 Author Contributions

SH conceived the study, wrote the simulation software, conducted the analysis, visualized the results, and wrote the original draft. JIV and APH conceived the study (equal), provided funding, supervision (equal), and edited the final draft (equal). MA conducted the electrophysiological recordings. SA wrote the patch-clamp software and curated the electrophysiological data.

## References

Ballico, M. (2000). Limitations of the Welch-Satterthwaite approximation for measurement uncertainty calculations. Metrologia, 37(1):61–64.

Ballouz, S., Mangala, M. M., Perry, M. D., Heitmann, S., Gillis, J. A., Hill, A. P., and Vandenberg, J. I. (2021). Coexpression of calcium and hERG potassium channels reduces the incidence of proarrhythmic events. Cardiovascular Research, 117(10):2216–2227.

Bell, D. C. and Fermini, B. (2021). Use of automated patch clamp in cardiac safety assessment: past, present and future perspectives. Journal of Pharmacological and Toxicological Methods, 110:107072.

Colatsky, T., Fermini, B., Gintant, G., Pierson, J. B., Sager, P., Sekino, Y., Strauss, D. G., and Stockbridge, N. (2016). The Comprehensive in Vitro Proarrhythmia Assay (CiPA) initiative Update on progress. Journal of Pharmacological and Toxicological Methods, 81:15–20.

Danker, T. and Möller, C. (2014). Early identification of hERG liability in drug discovery programs by automated patch clamp. Frontiers in Pharmacology, 5:203.

Fermini, B. and Fossa, A. A. (2003). The impact of drug-induced QT interval prolongation on drug discovery and development. Nature Reviews Drug Discovery, 2(6):439–447.

Fermini, B., Hancox, J. C., Abi-Gerges, N., Bridgland-Taylor, M., Chaudhary, K. W., Colatsky, T., Correll, K., Crumb, W., Damiano, B., Erdemli, G., Gintant, G., Imredy, J., Koerner, J., Kramer, J., Levesque, P., Li, Z., Lindqvist, A., Obejero-Paz, C. A., Rampe, D., Sawada, K., Strauss, D. G., and Vandenberg, J. I. (2016). A New Perspective in the Field of Cardiac Safety Testing through the Comprehensive In Vitro Proarrhythmia Assay Paradigm. SLAS Discovery, 21(1):1–11.

Gill, A., Flaim, S. F., Damiano, B. P., Sit, S. P., and Brannan, M. D. (1992). Pharmacology of bepridil. The American Journal of Cardiology, 69(11):11D–16D.

Gintant, G. (2011). An evaluation of hERG current assay performance: Translating preclinical safety studies to clinical QT prolongation. Pharmacology & Therapeutics, 129(2):109–119.

Heitmann, S., Vandenberg, J. I., and Hill, A. P. (2023). Assessing drug safety by identifying the axis of arrhythmia in cardiomyocyte electrophysiology. eLife, 12:RP90027.

Heitmann, S., Vandenberg, J. I., and Hill, A. P. (2025). Independent derivations of the axis of arrhythmia for predicting drug-induced torsades de pointes. British Journal of Pharmacology, 182(18):4299–4313.

Hughes, J., Rees, S., Kalindjian, S., and Philpott, K. (2011). Principles of early drug discovery. British Journal of Pharmacology, 162(6):1239–1249.

ICH (2005). The non-clinical evaluation of the potential for delayed ventricular repolarization (QT Interval Prolongation) by human pharmaceuticals S7B.

ICH (2022). E14 and S7B Clinical and Nonclinical Evaluation of QT/QTc Interval Prolongationa nd Proarrhythmic Potential–Questions and Answers.

Jalife, J. (2000). Ventricular Fibrillation: Mechanisms of Initiation and Maintenance. Annual Review of Physiology, 62(1):25–50.

Leishman, D. J., Abernathy, M. M., and Wang, E. B. (2020). Revisiting the hERG safety margin after 20 years of routine hERG screening. Journal of Pharmacological and Toxicological Methods, 105:106900.

Lester, R. M. and Olbertz, J. (2016). Early drug development: assessment of proarrhythmic risk and cardiovascular safety. Expert Review of Clinical Pharmacology, 9(12):1611–1618.

Llopis-Lorente, J., Gomis-Tena, J., Cano, J., Romero, L., Saiz, J., and Trenor, B. (2020). In Silico Classifiers for the Assessment of Drug Proarrhythmicity. Journal of Chemical Information and Modeling, 60(10):5172–5187.

Markandeya, Y. S. and Kamp, T. J. (2015). Rational strategy to stop arrhythmias: Early afterdepolarizations and L-type Ca2+ current. Journal of General Physiology, 145(6):475–479.

Matos, C. A., Ali, N., Augusto, A., Algarvio, R., Figueirinha, J., and Conceição, J. (2026). Predictive value of the hERG assay for anticipating the arrhythmogenic potential of new drugs. Drug Discovery Today, page 104615.

McMillan, B., Gavaghan, D. J., and Mirams, G. R. (2017). Early afterdepolarisation tendency as a simulated proarrhythmic risk indicator Electronic supplementary information (ESI) available. See DOI: 10.1039/C7TX00141J. Toxicology Research, 6(6):912–921.

OHagan, A., Cox, M., and Wright, L. (2022). Anomalous Behaviour of the Welch-Satterthwaite Approximation. J. Appl. Stat.

Perrin, M. J., Subbiah, R. N., Vandenberg, J. I., and Hill, A. P. (2008). Human ether-a-go-go related gene (hERG) K+ channels: Function and dysfunction. Progress in Biophysics and Molecular Biology, 98(2):137–148.

Redfern, W., Carlsson, L., Davis, A., Lynch, W., MacKenzie, I., Palethorpe, S., Siegl, P., Strang, I., Sullivan, A., Wallis, R., Camm, A., and Hammond, T. (2003). Relationships between preclinical cardiac electrophysiology, clinical QT interval prolongation and torsade de pointes for a broad range of drugs: evidence for a provisional safety margin in drug development. Cardiovascular Research, 58(1):32–45.

Roden, D. M. (2004). Drug-Induced Prolongation of the QT Interval. n engl j med.

Sager, P. T., Gintant, G., Turner, J. R., Pettit, S., and Stockbridge, N. (2014). Rechanneling the cardiac proarrhythmia safety paradigm: A meeting report from the Cardiac Safety Research Consortium. American Heart Journal, 167(3):292–300.

Singh, B. N., Ellrodt, G., and Peter, C. T. (1978). Verapamil: A Review of its Pharmacological Properties and Therapeutic Use. Drugs, 15(3):169–197.

Weiss, J. N., Garfinkel, A., Karagueuzian, H. S., Chen, P.-S., and Qu, Z. (2010). Early afterdepolarizations and cardiac arrhythmias. Heart Rhythm, 7(12):1891–1899.

Witchel, H. J. (2007). The hERG potassium channel as a therapeutic target. Expert Opinion on Therapeutic Targets, 11(3):321–336.

Witchel, H. J. (2011). Drug-induced hERG Block and Long QT Syndrome. Cardiovascular Therapeutics, 29(4):251–259.

Woosley, R. L., Heise, C., Gallo, T., Woosley, D., and Romero, K. A. (2019). Risk categories for drugs that prolong QT and induce Torsade de Pointes (TdP).

Yap, Y. G. and Camm, A. J. (2003). Drug induced QT prolongation and torsades de pointes. Heart, 89(11):1363–1372.

